# FastSD: A wraparound sparse dynamic programming approach for centromere monomeric decomposition

**DOI:** 10.64898/2026.12.09.772726

**Authors:** Ishaan Thota, Mark Chaisson

## Abstract

Centromeric DNA has long been among the most challenging regions of the genome to analyze. Despite the sequence of these regions being important to mitosis and meiosis, centromeres tend to be highly repetitive and mutate rapidly, making *de novo* assembly and sequence level analyses difficult. Recent developments in long-read sequencing data and assembly algorithms fully resolve these centromeric sequences, but analysis of variation remains a hurdle. The complexity of centromeric variation may be simplified by first annotating the repeat decomposition: the order and segmentation of monomer sequences that form a centromeric sequence with respect to a canonical monomer library. The fidelity of the repeat decomposition to the original sequence is governed by the size of the monomer library. While original methods such as StringDecomposer were written to find decomposition using libraries with fewer than 100 monomers, the runtime scales by the total size of the library and centromeric sequence, leading to prohibitive runtimes for large monomer libraries.

Here, we address two computational challenges for high-fidelity centromere decomposition. We first developed a clustering approach to define representative monomer sets of increasing resolution from 200 to 10,000 monomers that may be used to annotate the monomer decomposition of additional centromeres. We then made FastSD, a decomposition approach using sparse wraparound dynamic programming to perform rapid centromeric repeat decomposition at scale. FastSD scales with the number of *k*-mer matches, and runs up to 736 times faster than comparable tools on the same input while maintaining similar accuracy. The refined monomer annotations are useful to reveal domain structure not readily visible in sequence-based self similarity plots. We used FastSD to annotate 49 centromeric sequences from diverse genomes to identify population stratification, finding that 89% of monomers are significantly enriched in at least one continental population. As the number of telomere-to-telomere genomes increases, we anticipate FastSD to be a critical tool for rapid and accurate analysis of centromeric variation.

## 2 Introduction

Centromeres are one of the most challenging regions of the human genome to study due to their highly repetitive nature.[26, 14] However, due to recent advancements in long-read sequencing [9, 25] and assembly algorithms[18, 15, 4] it is now possible to assemble telomere-to-telomere (T2T) assemblies with fully resolved centromeric sequences. This has resulted in an era of automated assembly of centromeric sequences, beginning with the first complete human genome [1, 15], then expanding to multiple genomes [12] and populations [11].

Centromeres are composed of tandem arrays of alpha satellite sequences (*α*Sat), an AT-rich 171-base sequence repeated tail-to-head up to tens of thousands of times. [26, 27] The *α*Sat sequences have relatively high sequence divergence of 20-40%, but are further organized into higher order repeats (HORs). These are composed of 6-10 *α*Sat sequences, and are hierarchically repeated such that HOR units from the same array can share over 95% identity.[12]

The comparison of human centromeric sequences has revealed insight into centromere evolution [12], mutation rate [16], and disease. [13] The scope of variation in T2T assemblies was initially revealed using visualization [24, 22]. Due to the repetitive nature, high degree of polymorphism, and mechanisms of evolution, it is challenging to compare centromeric DNA with alignment based methods that are used for euchromatic DNA [3]. Initial comparative studies instead focused on characterizing the global structure and size [12, 11] using tiled sequence mapping [10] and parameter-free alignment that allows for edits beyond insertion and deletion operations. [3] Comparisons of centromeric sequences at the haplogroup scale have also been performed using the frequency and clustering of rare fixed-length sequences (*k*-mers) [21, 28].

The monomer decomposition is an alternative representation of centromeric DNA that can facilitate fine-grain comparative analysis. In this approach, a library of alpha satellite sequences (query) and a target centromere are given as input, and a decomposition is formed as a concatenation of query sequences that have minimal edit distance to the target. This was originally solved using wraparound dynamic programming with a multi-query database [5] in the StringDecomposer method, where they demonstrated that alignment and assembly are improved when performed in monomer space compared to sequence space. While successful, this initial study was limited by the number of monomer sequences (twelve from Alpha-Centauri with DXZ1 as a template) used for decomposition that were available. With hundreds of centromeric sequences that are now available [11], centromeric decomposition may be performed with libraries of monomers derived from large populations reflecting human sequence variation in highly variable centromeric sequences.

The StringDecomposer decomposition reflects an exact solution to the decomposition problem, which runs in time and space complexity that scales by the product of the total monomer space size by centromere size effectively by evaluating a full dynamic programming matrix for each monomer against the centromere. However, because of the divergence of monomers, much of the solution space reflects alignments of many mismatched monomers to the centromere, and high-quality alignments are contained within sparse regions of full matrices. Sparse-dynamic programming [6] (SDP) is an alignment paradigm that supports such problems where a query and reference may be rapidly compared with shared *k*-mers, and alignments defined as a set of *k*-mers of maximal cardinality with the same order and orientation in query and target genomes. Here, the SDP paradigm is adapted for wraparound dynamic programming in order to rapidly decompose centromeric sequences with monomer databases two orders of magnitude larger than what is computationally feasible with the exact solution to the string decomposition problem. This approach was implemented in FastSD, and used to annotate the chromosome 1 assemblies from the Human Genome Structural Variation Consortium, phase 3 (HGSVC3).[12]

## 3 Methods

### 3.1 Monomer Generation

The first challenge in monomer annotation is to define a reference database of monomers to be used in annotating additional collections of genomes. The initial StringDecomposer decomposition method used a limited monomer library of 12 monomers identified using Alpha-CENTAURI [20]. To generate more complete libraries, we first annotated eight chromosome one HOR regions in HGSVC3 using StringDecomposer with the Alpha-CENTAURI monomers to determine repeat boundaries with respect to the limited monomer libraries. This identified an initial non-redundant set of 79,973 monomers. We then applied k-means clustering on the cosine similarity of their nine-mer composition to generate representative sets of monomers of size 200, 500, 1000, 2000, and 10,000. An example of k-means clustering on a limited set of monomers within the context of their hierarchical relationship is shown in Fig. 1.

**Figure 1:**
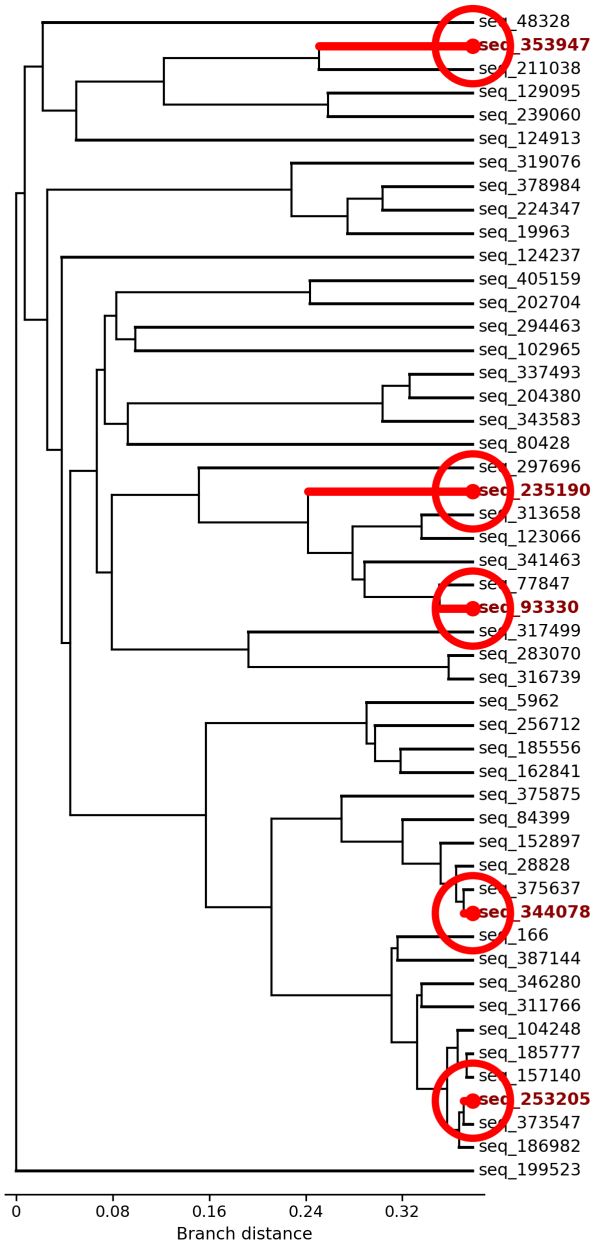
An illustrative UPGMA tree on a set of 50 monomers clustered from annotations on 58 chromosome 1 centromere assemblies from HGSVC3. K-means clustering (k=5) on the cosine distance of its nine-mer composition was used to identify representative monomers to demonstrate the spread of monomer choice.

**Figure 2:**
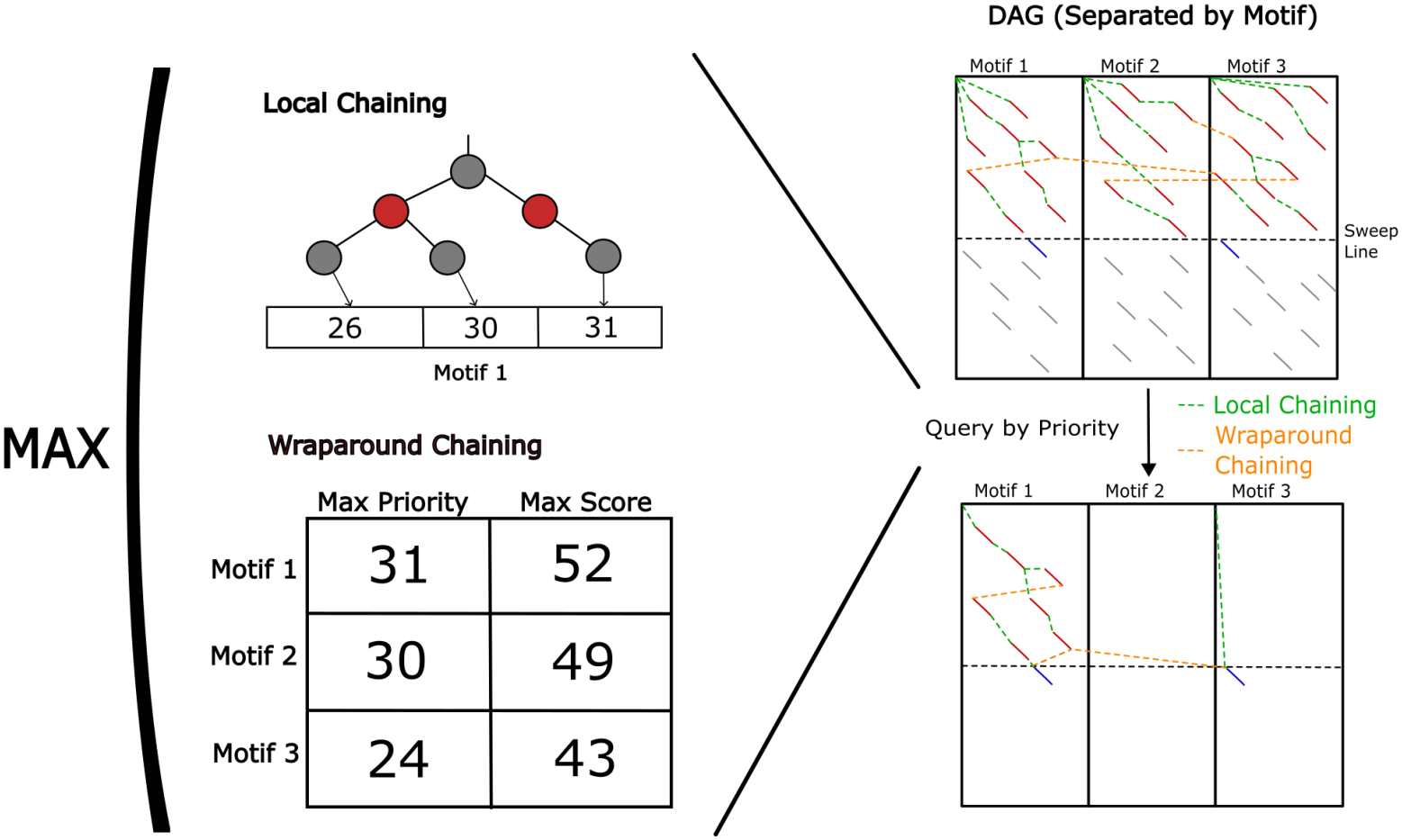
Representation of main algorithmic loop of FastSD. Each loop iterates the sweep line along the target query, and queries for the optimal chain candidate for each seed starting at the position of the sweep line. The query accesses the data structures on the left, representing an array of the best chains from each monomer and the RegionManager for each monomer. These return the best wraparound and local chain respectively, and the best is chosen to chain to the seed.

### 3.2 String Decomposition Problem

Consider the problem of decomposing a target string *S* with a set of *n* patterns *P*, all defined on the standard nucleotide alphabet Σ = {`A,C,G,T`}. Given an edit distance function *D(p,q)* the string decomposition problem is to find a list *L* = (*p*_1_, …, *p*_*m*_) of patterns from *P* such that when they are all concatenated in order to form *L*_*s*_, the distance *D*(*L*_*s*_, *S*) is minimized. The Seed-based String Decomposition problem (SSDP) is a relaxed version of the String Decomposition problem, where its optimal solution should closely resemble the optimal solution for the original String Decomposition problem, but is limited to where there are exact *k*-mer matches.

The input to the SSDP is the target *S*, the monomer library *P*, and a positive seed length *k*. Seeds are represented by the format *U* [*i* : *j*), which is the substring from zero-based coordinate *i* through coordinate *j* − 1. The set of exact *k*-mer seeds is

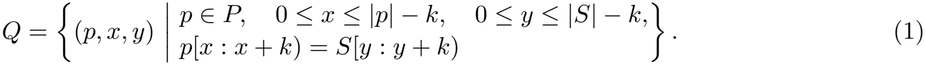

Here *p* identifies the matched monomer, *x* is the start in *p*, and *y* is the start in *S*. The inclusive endpoints are (*x* + *k* − 1, *y* + *k* − 1). The SSDP seeks a legal chain of seeds maximizing its final priority, as defined in Section 4.

### 3.3 Scoring Models

Chains are scored under either the Manhattan or Chebyshev distance metrics. For a chain *c* being extended to include seed *s* to make *c*^*′*^:

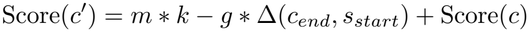

Here *m* is the match reward per base, *g* is the gap penalty weight, and Δ measures the distance from the predecessor endpoint to the new seed start. The instance where there is only one seed is the base case, where the score of the previous chain is zero and the distance is calculated from the beginning of the seed to the origin. The endpoints of a match may be described as a point *p* on a Cartesian plane with *x* and *y* components *p*_*x*_ and *p*_*y*_, with *x* components corresponding to locations in monomers, and *y* locations on the target. For coordinates *a* and *b* we define two distances:

#### Manhattan

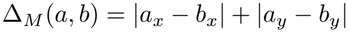

#### Chebyshev

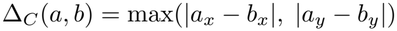

Because Manhattan distance adds the distance components together, this model only bridges the space between seeds by exclusively using gaps. For reasons explained later, the Manhattan distance is the fastest model to score, therefore making it the default for FastSD. The Chebyshev distance better represents the cost of spaces between seeds by mismatching as far as possible before introducing gaps when the gap and mismatch costs are equal.

### 3.4 Scoring a chain

Chains may be scored using either distance metric. Let *c*^*′*^ denote the prefix of a chain *c* obtained by removing its final seed *s*. The score of *c* can be defined recursively as follows:

#### Manhattan Score

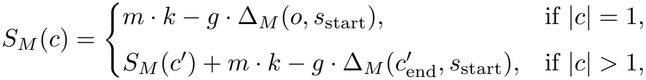

#### Chebyshev Score

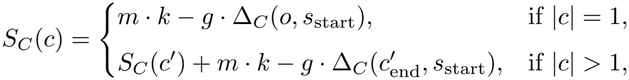

where *m* is the match weight, Δ_*M,C*_ are the corresponding distance metrics, *g* is the gap penalty weight, and *o* is the origin (0, 0) of the alignment matrix.

## 4 Priority

The naive approach to finding the optimal chain candidate for a seed requires calculating the score of every legal chain candidate, resulting in an *O*(|*Q*|) worst-case query over the seed set *Q*. The query can be significantly improved by establishing an ordering of the seeds such that the optimal chain candidate is first for any given position in the target sequence being processed. We order chains by a priority *P* (*c*) calculated as:

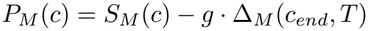

FastSD assigns each pattern *p* ∈ *P* a terminus *T*_*p*_ = (|*p*|, |*S*|) in monomer–target coordinate order. Each terminus coordinate is one past the last base on its axis. For a seed *s*, the candidates are the chains eligible for the specified transition. The priority can then be calculated for each candidate at the time of processing. Let C_*s*_ denote the set of legal chaining candidates for seed *s*, with priority *p*(*c*) and chaining score *S*(*c, s*). Additionally, let 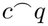 represent the chain *c* with the seed *q* chained to the end. The following theorem is defined in [2] and establishes efficient construction of optimal chains of matches in sparse dynamic programming for aligning a pair of sequences:

### Theorem 4.1

(Priority Ordering For Manhattan Distance). *For a seed q, let i and j be legal local predecessors on the same monomer as q, with both endpoint coordinates preceding the corresponding start coordinates of q. Then*

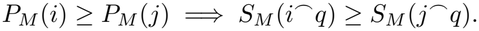

This ordering simplifies querying for the optimal chain for *s* to join, as the highest priority legal candidate would also be the highest scoring legal candidate.

### 4.1 Priority for chaining within monomers (Manhattan)

Our proof for the optimality of chaining from multiple monomers builds on the proof of Theorem 4.1. We reproduce the proof from [2] for clarity of the optimality of wraparound-monomer chaining. Let there be two chains *c* and *c*^*′*^ such that *p*_*M*_ (*c*) ≥ *p*_*M*_ (*c*^*′*^) where *p*_*M*_ () is the priority function for Manhattan distance. The following is an expansion of the definition of priority, and works because the coordinates of the terminus are guaranteed to be greater than or equal to any other coordinate between the two strings.

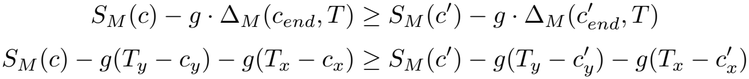

Now consider a seed on the same monomer with starting point *q*, where 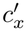, *c*_*x*_ *< q*_*x*_ and 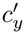, *c*_*y*_ *< q*_*y*_.

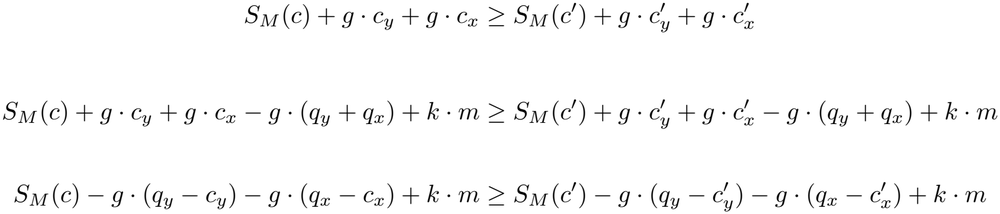

Both sides now match the formula for chaining to a new seed with Manhattan distance.

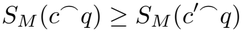

The inequality between the priority of two candidate chains indicates the direction of the inequality between their scores as candidates, establishing the ordering among legal local predecessors. The same algebra applies to chains that include earlier wraps when both *S*_*M*_ and the score term in *P*_*M*_ are replaced by the accumulated Manhattan score.

### 4.2 Querying for Maximum Priority Local Chain

Proof 4.1 supports a property of priority that may then be leveraged to quickly determine the optimal chain candidate from legal chains that terminate on the same monomer as the seed in question. In sparse dynamic programming, these seeds are usually processed in order of their start position in the target sequence followed by the order of their start position in the query sequence. Processing in this order is necessary because candidate matches must terminate before the seed in the target sequence. This still leaves the question of the constraint in the monomer dimension. The data structure supporting this query needs to support continuous updates while also finding the highest priority chain that terminates before a given index in a specified monomer. The optimal chain is not always unique for every position, as contiguous positions can share the same optimal chain candidate. As such, the monomer axis can be partitioned into contiguous regions where every point in the same region has the same chain as the best eligible predecessor. The regions are stored in a balanced binary search tree that may be queried to identify the region containing that coordinate. On the monomer axis, a newly eligible chain with endpoint *x*_*e*_ first applies at *x*_*e*_ + 1. If the priority in that region is lower than the new chain priority, the region is split at *x*_*e*_ + 1 as needed and the new chain is stored there. Then if it also has higher priority than the chains assigned to neighboring regions, its region extends to consume those lower-priority regions. Every inserted boundary can only be consumed by the extend operation once, so the propagation work is amortized over insertions. Therefore, tree lookup and boundary insertion each require *O*(log *r*) time, where *r* is the number of regions currently stored. Since *r* is bounded by the monomer length, a local-candidate query takes *O*(log |*m*|) time and avoids the *O*(|*C*|) scan over all previously generated chains.

### 4.3 Wraparound chaining

The previously shown local chaining only continues the current copy of a monomer. Wraparound chaining is necessary to close a copy of a monomer and open a new copy from the library. Notably, the two copies may have the same monomer identity to indicate a repeated monomer. For a predecessor chain *c* ending on monomer *a* at (*c*_*x*_, *c*_*y*_) and a new seed *q* starting at (*q*_*x*_, *q*_*y*_) on monomer *b*, a wraparound transition is only legal when *c*_*y*_ *< q*_*y*_ and *a* precedes *b*, represented by *a* ≺ *b*. Its distance is

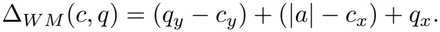

This accounts for distance from the end of the *x* coordinate of the chain to the end of its respective monomer as well as the distance from the start of the monomer of *q* to its *x* coordinate. Theorem 4.1 only gives effectiveness of priority for chaining between a seed and any candidate chains whose end points are before both coordinates of the seed on the same monomer. This new distance metric can then be factored into a new scoring model that switches between the two distances depending on whether the seeds being chained share a monomer of origin:

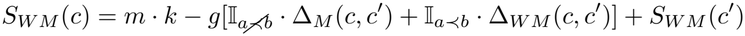

When calculating priority for the purposes of wraparound-monomer chaining, it is possible to define a universal terminus across all monomers, but this favors large gaps between monomers. Furthermore, a universal terminus sets the length of the reconstructed sequence *a priori*, although this should be solved through monomer decomposition. Proofs 4.1 and 4.3.1 require that the terminus lie beyond the point of chaining on both the pattern axis and the query axis; behavior can be inconsistent when this assumption does not hold. To extend priority to multiple monomers, or repeats of the same monomer, a separate wraparound-monomer priority is calculated as:

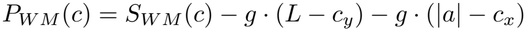

This priority uses a different terminus depending on the monomer of origin *a* for the last seed of a chain *c. L* − *c*_*y*_ is the distance component corresponding to the target sequence and *a*_*len*_ − *c*_*x*_ is the distance component corresponding to the reference. The wraparound-monomer chaining case also breaks the shared-terminus assumption in Proof 4.1, requiring a separate proof that wraparound-monomer priority preserves the candidate score ordering.

#### Theorem 4.2

(Priority Ordering For Wraparound-Monomer Manhattan Distance). *For a seed q, let i and j be legal wraparound predecessors. Then For a seed q, let i and j be legal wraparound predecessors, with their y axis endpoint coordinates preceding the corresponding start coordinates of q. Then*

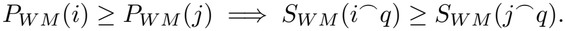

#### 4.3.1 Priority Proof for Wraparound-Monomer Chaining

Let there be two chains with end points *c* and *c*^*′*^ respectively, such that *P*_*WM*_ (*c*) *> P*_*WM*_ (*c*^*′*^) where the *x* coordinate represents positions on their respective monomer and the *y* coordinate represents the position on the target string *S*. Additionally, let *c* occur in monomer *a* and *c*^*′*^ occur in monomer *b*. Assuming that the length of both chains is less than or equal to *L*, where *L* is the length of the target sequence, the following is an expansion of the definition of priority:

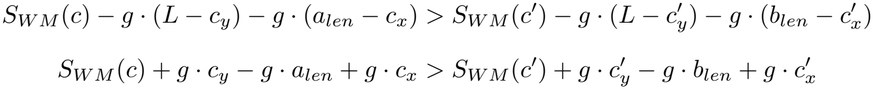

Now consider a seed in a new monomer instance *d* with start point *q* to chain to where 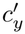, *c*_*y*_ *< q*_*y*_.

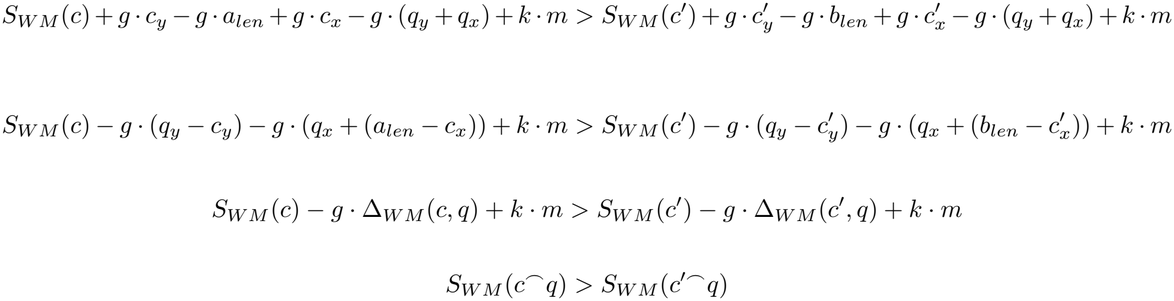

Both sides now match the formula for chaining to a new seed with the wraparound-monomer version of Manhattan distance. This once again proves that priority in this case is sufficient for determining which candidate is optimal to chain to in this new case.

### 4.4 Manhattan Chaining Algorithm Overview

By using the priority formulas mentioned before, computing the optimal chain candidate for any one seed is reduced to a query for the highest-priority legal chain candidate. When finding that optimal chain for a particular seed *q*, the algorithm splits all candidate chains into two types: local and wraparound predecessors. The two cases are checked independently because of the results of theorems 4.1 and 4.2. Theorem 4.1 compares chains that end on the same monomer, whereas 4.2 compares chains that end on different monomers. Their priority values therefore cannot be compared directly; so the algorithm first identifies the best candidate in each class and then compares the two resulting extension scores.

A RegionManager is maintained for each monomer to retrieve the best local candidate. It represents the monomer coordinate range as a set of regions, each associated with the highest-priority chain that is eligible throughout that interval. Region boundaries are stored as keys in a balanced search tree. A query uses the first boundary greater than the seed coordinate to locate the containing region and return its stored chain in *O*(log *r*) time, where *r* is the current number of regions. When a newly eligible chain has higher priority than the chain stored in an adjacent region, the update replaces that region and propagates across lower-priority neighboring regions. The chains themselves are stored in a directed acyclic graph where each node represents a seed and each edge points to the preceding seed on its chain.

For a seed *q* on the current monomer, every wraparound candidate incurs the distance from the end of its source monomer to the monomer boundary and then from the beginning of the current monomer to *q*. The terms that depend on *q* are identical for all wraparound candidates, so the wraparound-monomer priority from 4.2 determines the same ordering as their extension scores. As such, only the highest wraparound chaining priority needs to be tracked, resulting in *O*(1) queries for the best wraparound candidate. Once the maximally scoring option out of the local and wraparound candidates is found, the new chain is added to the DAG and the next seed at the same index in *S* is processed. Once an index is fully scanned, the wraparound-priority tracker and RegionManagers are updated before moving to the next index. This update step runs in *O*(*M*) where *M* is the combined length of every monomer in the library, but is much faster in practice.

As the algorithm loops through every index in *S*, it keeps track of the seed that terminates the highest-priority chain it has seen so far. Once the algorithm finishes processing every seed, it backtracks through the DAG starting from the end of the highest-priority chain. This list of seeds is converted to a list of monomers, then concatenated to output the final reconstructed string.

#### 4.4.1 FastSD Algorithm

Let (*x*_*s*_(*s*), *y*_*s*_(*s*)) and (*x*_*e*_(*s*), *y*_*e*_(*s*)) be the start and inclusive end coordinates of seed *s* on its monomer and the target, respectively. Let *p*(*s*) be the monomer matched by seed *s*. Write *p*(*c*) and (*x*_*e*_(*c*), *y*_*e*_(*c*)) for the monomer and endpoint of the last seed in chain *c*. In the algorithms below, score(*c*) is the accumulated Manhattan chaining score *S*_*WM*_ (*c*). The local priority *P*_*M*_ (*c*) uses this score and the terminus (|*p*(*c*)|, |*S*|) of the local alignment matrix. Both priorities are −∞ for a null chain ⊥.

##### Algorithm 1

FastSD Manhattan chaining and reconstruction

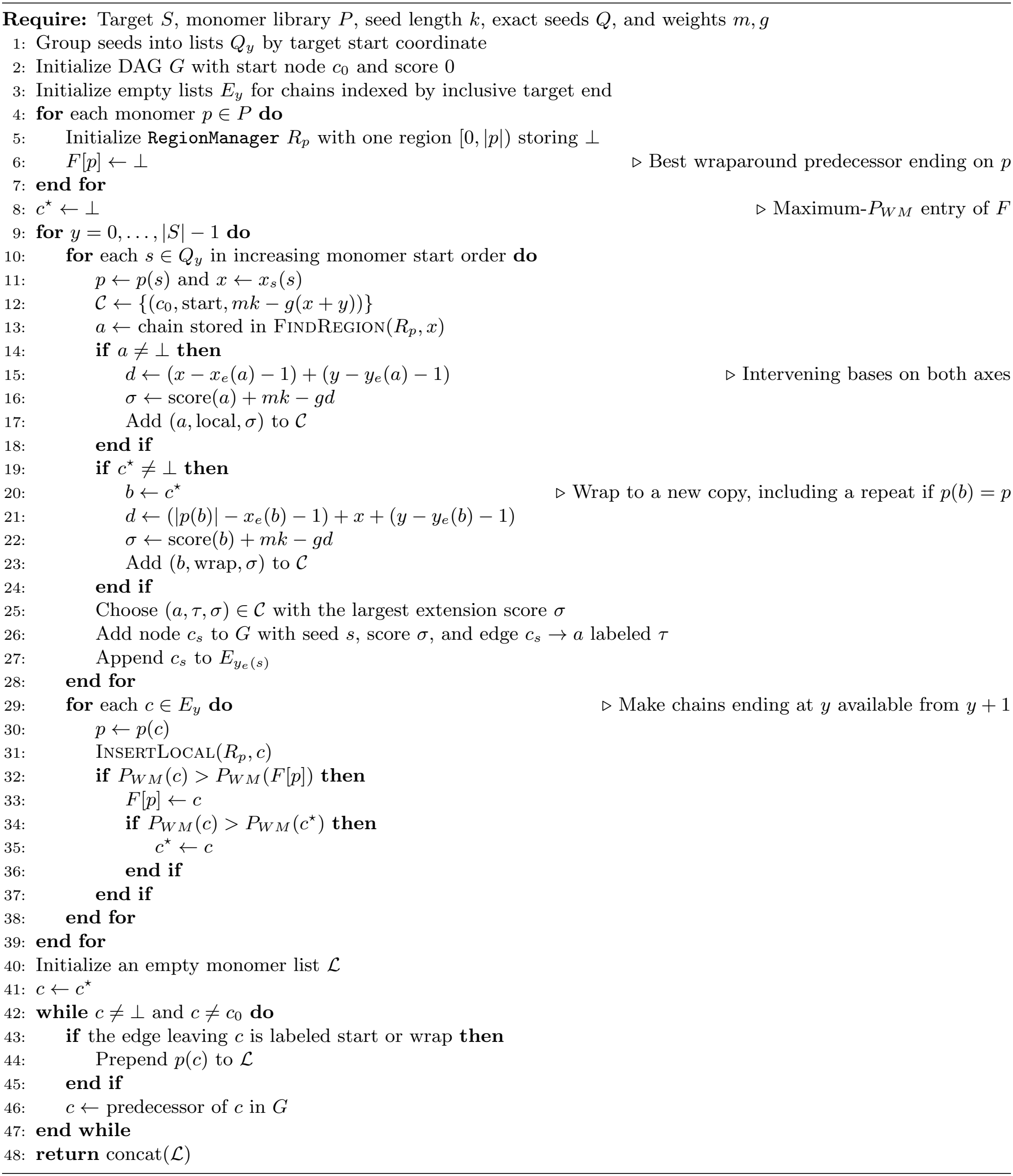

## 5 Results

We first generated monomer libraries to benchmark monomer decomposition algorithms for human chromosome 1. The initial StringDecomposer annotation of eight chromosome one HOR regions from the HGSVC3 genomes yielded an initial set of 79,973 non-redundant monomers. We applied k-means clustering to this set to determine representational monomers for libraries of size 200, 500, 1,000, 2,000, and 10,000. While FastSD is capable of annotating centromeric sequence with larger monomer libraries (5,000 and above), the StringDecomposer [5] and WavefrontStringDecomposer [17] methods did not run on this size, and larger monomer sets were excluded from benchmarking for those tools.

The benchmarking was performed by running each monomer decomposition tool on HGSVC3 chromosome 1 centromeres, reconstructing centromeric sequences based on the concatenated monomers from the decomposition, and comparing the reconstructed sequences to assemblies as ground truth. We found that whole-genome alignment with methods such as minimap2, lra [19], and winnowmap [8] matched only portions of reconstructed sequences. Because full dynamic programming alignment does not scale to the size of a centromere, we used a combination of local alignments and alignment order to evaluate reconstruction accuracy.

Reconstructed sequences were split into 5kb subsequences (pseudo-reads) that were enumerated and aligned to the full centromere assembly with minimap2[10], and the average percent identity calculated across alignments. To measure global accuracy of reconstruction, we also calculated a metric on the longest increasing subsequence of the pseudo-read enumeration values permuted by the order they mapped to the reference, and divided by the number of pseudo-reads in that reconstruction. Values of this longest increasing subsequence fraction (LISF) metric near one indicate that the reconstruction preserves the global order in the assembly.

The *k*-mer size is the most influential parameter for the accuracy and speed of FastSD. We first assessed different values of *k* using a 1000 monomer database on chromosome 1 assemblies. As with all sparse alignment methods there is a balance between runtime and accuracy, where increasing *k* decreases runtime (Fig. 3a), but also decreases accuracy (Figs. 3b,c). For *k <* 7, there was a dramatic increase in runtime. We selected *k* = 12 as an empirical optimal for runtime versus accuracy, and use this value for all benchmarking and as a default for FastSD analysis. We then performed benchmarking using FastSD, WSD, and StringDecomposer against all chromosome 1 centromere assemblies in HGSVC3 for each monomer database. As expected, the average percent identity increases for all methods as the monomer database size increases due to the greater monomer resolution.

**Figure 3:**
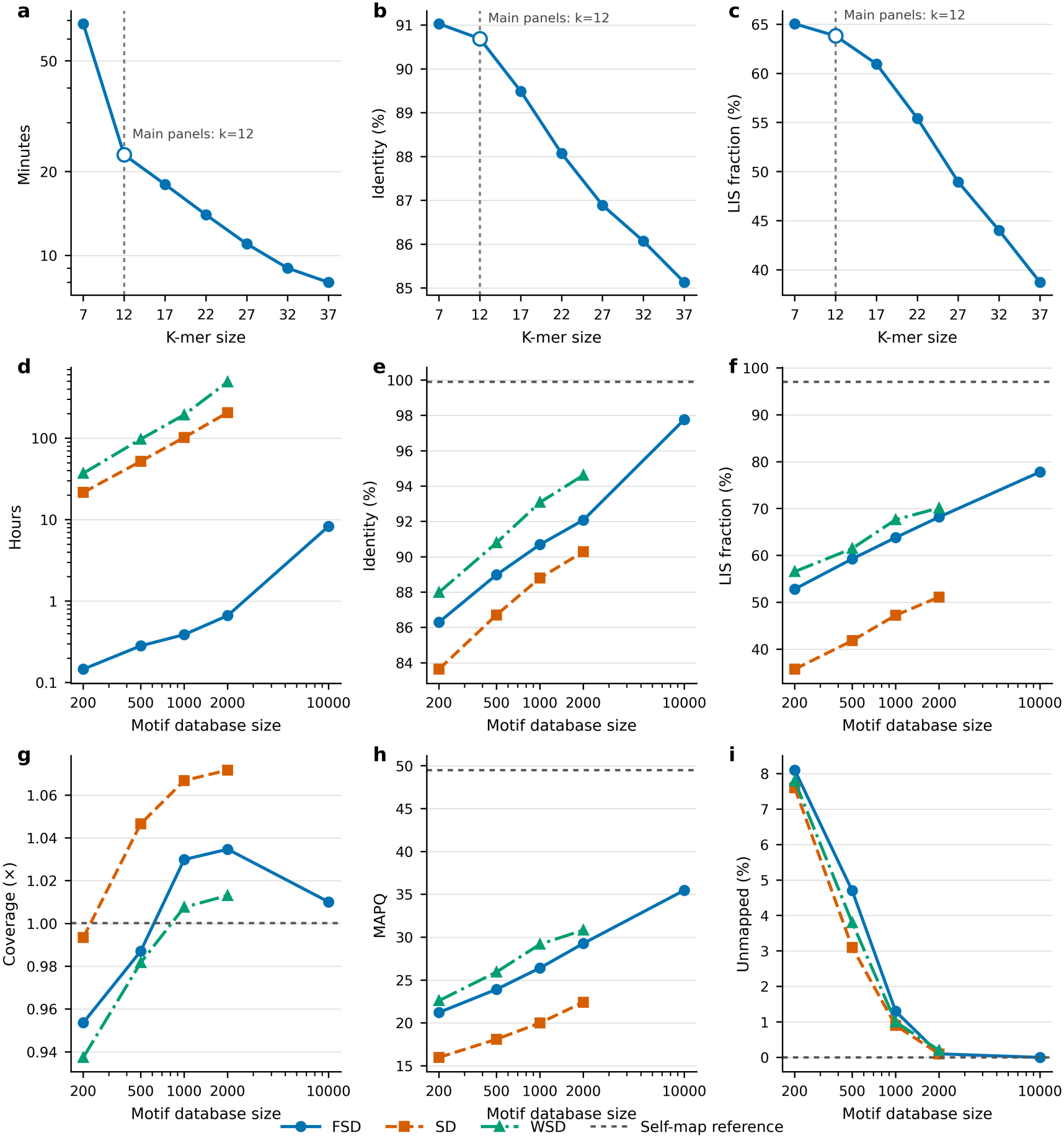
Benchmarking of FastSD for *k*-mer calibration and relative performance. Only FastSD ran on the 10k monomer dataset within seven days and with 300GB of memory. **a-c** Evaluation of FastSD runtime (a) and accuracy by alignment of 5kb pseudo-reads against the chromosome 1 ground truth (b) as well as longest-increasing subsequence (c), each using the 1,000 monomer set against chromosome 1. **d-i**, Benchmarking of FastSD (FSD), StringDecomposer (SD), and WavefrontStringDecomposer (WSD). Dashed line is result of self-mapping pseudo-reads generated from the assembly. **d**, Runtime of execution for wall-clock time of single-threaded decomposition. **e**, Mean percent identity of aligned pseudo-reads. **f**, Longest increasing subsequence as a fraction of total mapped pseudo-reads. **g**, Mean coverage of mapped pseudo-reads. Values above 1 reflect overlapping pseudo-reads from insertions in reconstructed sequence. **h**, Mean mapping quality of pseudo-reads. **i**, Fraction of unmapped pseudo-reads.

We then assessed runtime and decomposition accuracy across all monomer library sizes. When run with standard parameters, FastSD ran up to 317 times faster than StringDecomposer, and 736 times faster than WSD, each calculated with single-threaded runtime (Fig. 3d). The gap between methods widens with increasing monomer database sizes, as FastSD is 147 times faster than StringDecomposer when run with 200 monomers, and increases to 309 times faster at 2k monomers. Performance still remained fast for runs with very small values of *k* over the 1k database, as FastSD took 68 minutes when run with 7-mers and 23 minutes when run with 12-mers (Figs. 3a,d). The average identity of all three tools was within four percent of each other, with FastSD consistently ≈2% lower than WSD and two percent above StringDecomposer(Fig. 3e). When we evaluate FastSD with partial matches, the accuracy increased an average of 2%(Fig. **??**b). There was a more pronounced difference in LISF between methods; both WSD and FastSD ranked higher than StringDecomposer by 15 percentage points(Fig. 3f).

The monomer reconstructions could bias against reflecting certain regions of the centromere. While the LISF can give some insight into this, we also calculated the mean coverage per base in the centromere of aligned pseudo-reads for each of the three methods (Fig. 3g). Any deviation from one represents either insertions or deletions in the reconstructions, resulting in a different number of pseudo-reads than expected or multiple pseudo-reads mapping to the same location. All of the results were 1*±*0.07, but there is a notable trend towards deletions when fewer monomers are available, and insertions when more monomers are available. To ensure the coverage is not an artifact of alignment degeneracy, we also computed the average mapping quality value. The mapping quality increased for each method across all library sizes, as expected with the greater diversity of reconstructed sequences (Fig. 3h). We similarly calculated the percentage of unmapped pseudo-reads, as there are inevitably reads that fail to map to low confidence areas of the reconstruction, usually in the pericentromere (Fig. 3i). When the database is small, rare monomers are necessarily left out, explaining the higher unmapped rate of 8.1% at 200 monomers and the much lower unmapped rate of 0.1% at 2k monomers.

To control for alignment artifacts, the centromere assembly was divided into pseudo-reads and aligned back to itself to offer a functional upper bound on the accuracy of the tools, represented by the dashed line(Figs. 3d-i). While most metrics showed perfect alignment quality or identity, the mean LISF for the self-alignment control was 0.9705 due to degenerate alignment of exact duplications affecting the order of aligned pseudo-reads.

The 10,000 monomer database could only be processed by FastSD, and continued the trend of improved overall accuracy metrics (Figs. 3e-i). The FastSD reconstruction using the large database had an average coverage of 1.010, correcting the previously inflated coverage metric back towards one. The average identity jumped to 97.77%, showing the contribution that these larger monomer datasets can offer. This increase in identity did come at a cost of runtime, with the 10,000 monomer run taking 8 hours and 18 minutes compared to the 2000 monomer runtime of 40 minutes. This large increase was a product of the larger monomer database catching variants of monomers with more minute differences, resulting in a much larger number of seeds to process due to the increased similarity between monomers.

We visualized the reconstructed repeat array topology using StainedGlass[24] for each of the methods and the original sequence (Fig. 4) for reconstructions using the 200-monomer database. All three reconstructions show clear annotation of the central repeat array in a near identical fashion. The assembly itself displays less similarity overall because it retains all of the point mutations and noise present in the actual centromere, while decomposition annotations reduce the degree of noise using the restricted monomer database. In contrast, the use of monomers for annotation constrains higher-order repeat diversity and highlights two separate repeat domains around 2.2-2.5Mb into the centromere that are not as visible from the StainedGlass view of the assembled sequence. A notable difference between the three algorithms is seen in the pericentromeric regions of the reconstructions, where the blue shade in all four figures indicates a lower degree of similarity. The reconstructions annotate a sparse array near the start of the centromere that is not seen in the assembly itself.

**Figure 4:**
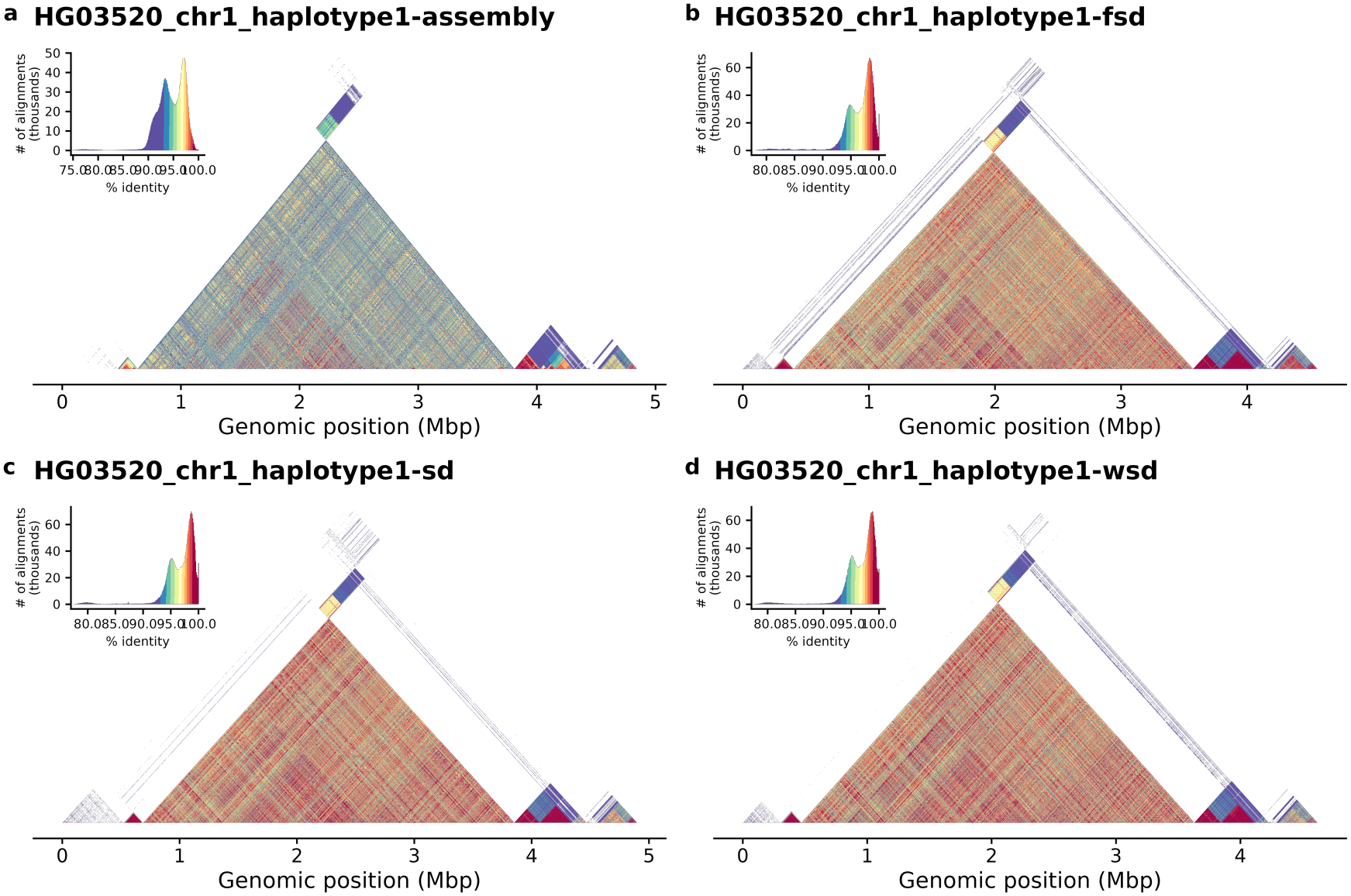
StainedGlass plots of Chromosome 1 haplotype 1 from HG03520. **a** the assembled reference, **b**, FastSD, **c**, StringDecomposer, **d**, WSD. Each non-reference sequence is reconstructed from the output of each respective tool once the monomer sequences are concatenated in order of decomposition.

We used FastSD to annotate the monomer composition on all HGSVC3 chromosome 1 centromeres, and examined the distribution of monomer composition across continental populations. The relative abundance share of a monomer (RAS) for a continental population *d* ∈ *D* is computed as: (Fig. 5):

**Figure 5:**
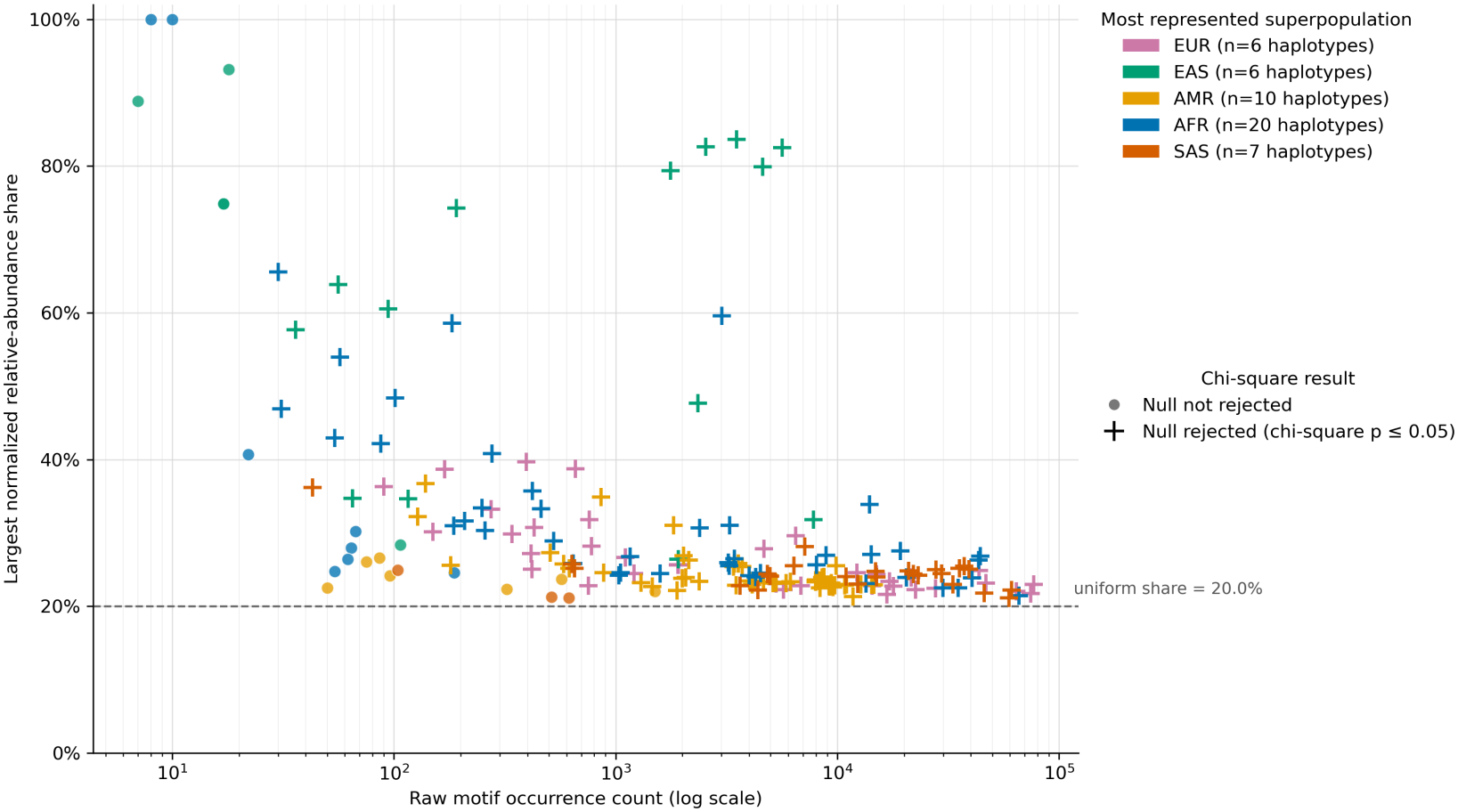
Stratification of monomers by population. Each monomer from the 200 monomer database is shown by the relative abundance of their most enriched population in HGSVC3 genomes. The raw monomer occurrence count reflects the total annotation count across HGSVC3 genomes. Monomers that are significantly diverged (*p* ≤ 0.05) compared against a uniform distribution are identified using crosses.

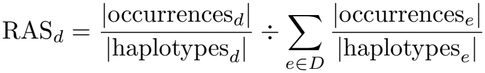

The most frequently used monomers were relatively uniformly distributed throughout superpopulations, with no frequent monomer exceeding a RAS of more than 30%. The majority of monomers were enriched in at least one population, with 177 out of 200 monomers qualifying, consistent with suppressed recombination at centromeres [23]. There was also a notable family of similar monomers that were largely found in East Asian haplotypes while also having thousands of occurrences that were largely missing from other populations (Fig. **??**).

## 6 Discussion

Centromeres are a fundamental component of eukaryotic biology, and while it is known to have sequence level determinants of function, the fine grained complexity of these regions is difficult to study due to the inherent repetitiveness.[7] These challenges motivated alternative representations of centromeric sequences, among which string decomposition has emerged as an effective framework for studying repetitive structure at monomer resolution.[5] FastSD provides an approximate solution to the string decomposition problem that is up to 736 times faster than other tools, while still accurately reconstructing centromere sequences. As catalogs of alpha-satellite diversity continue to expand, FastSD will be an important method to study centromere composition at scale. The effect of library size shown in the benchmarks illustrates this strength, as the effect of large and diverse monomer libraries on the accuracy of the decomposition is made apparent (Fig.3 e-i).

The StainedGlass plots also show the potential of these reconstructions to eliminate noise and retrieve the underlying repeat structure. This functionality could prove useful when comparing across different chromosomes, or even across different species. The benchmarking metrics used here have limitations, however, as seen in the LISF metric. Mapping tools struggle to remap pseudo-reads in repetitive regions, even when taken exactly from the sequence itself, resulting in a self-map LISF of 0.9705. Mapping in monomer space to ground truth decompositions would be an ideal future step to take to improve benchmarking.

The results found also leave many possible directions for further investigation. Notably, many of the measurements of centromere divergence are rooted in standard edit distance, despite centromeres being significantly enriched in tandem repeats. As such, traditional metrics of edit distance are likely an insufficient representation of the mutational dynamics of the centromere. This issue has been addressed in the UniAligner method [3], but by leveraging a fine-grained monomer annotation of a centromere, the order of duplications may be more easily determined than when using sequence alone because the duplication structure will be identified by monomer order. FastSD may also support assembly workflows that use monomer-level representations, extending the applications demonstrated for StringDecomposer. Additionally, the method of monomer generation could be weighted towards diversity by generating a separate monomer set for pericentromeric regions. This would address the issue posed by pericentromeric decomposition as seen by the variation between the tools in their StainedGlass representation.

## 7 Acknowledgments

Funding: M.J.P.C and I.T. were funded by the National Human Genome Research Institute grants R01HG011649 and U24HG007497.

## 8 Data availability

Monomer libraries and centromere annotations are available at https://doi.org/10.5281/zenodo.24764080.

## 9 Code availability

Code is available at: https://github.com/orgs/ChaissonLab/fast_sd

