## Supplement for "FastSD: A wraparound sparse dynamic programming approach for centromere monomeric decomposition"

### FastSD Supplement


December 2026

#### S1 Heuristics

A collection of different heuristics were also implemented to allow for greater control over monomer decomposition. First, the previously mentioned methods do not take into account the length of any given chain. This can result in a reconstruction that has a different monomer count from the target sequence. To account for this, a single terminus point is simulated at $(L, L)$ giving the priority formula:

$$P_i(c) = S_M(c) - (L - c_{end-y}) - (L - c_{len})$$

The two distance terms measure how much of the target remains unprocessed, $L - c_{end-y}$, and how much of the simulated reconstruction remains unfilled, $L - c_{len}$. Consequently, chains that have advanced further through both the target and the reconstruction receive higher priority when their alignment scores are equal. Next, to penalize larger insertions, this cost is further augmented with an off-diagonal penalty $|c_{end-y} - c_{len}|$, giving the priority:

$$P_i(c) = S_M(c) - (L - c_{end-y}) - (L - c_{len}) - |c_{end-y} - c_{len}|$$

Additionally, match and gap costs are parameters analogous to the corresponding costs in classical sequence alignment. The match cost rewards exact $k$-mer coverage, whereas the gap cost penalizes unmatched distance between consecutive seeds.

Lastly, to reduce the total number of seeds, overlapping seed hits are merged only when they occur on the same monomer and lie on the same monomer-to-target diagonal; under these conditions, their union remains a single exact match. The merged seed is the maximal exact-match interval covered by those compatible hits. This is especially important when monomers in the input set differ at only a few positions, because closely related monomers can generate many redundant seeds. The operation is analogous to the “extend” step in seed-chain-extend algorithms. Although merging can remove alternative seed boundaries and therefore slightly reduce accuracy, it accelerates decomposition with extremely large monomer databases.

#### S2 Tagged Deque for Seed Extension

The extend case combines overlapping seeds that represent the same ungapped match rather than storing each seed as a separate link in a chain. Let a seed be represented by

$$s = (t_s, t_e, p_s, p_e, m),$$

where $[t_s, t_e]$ and $[p_s, p_e]$ are its inclusive intervals in the target and pattern, respectively, and $m$ identifies the matched pattern. The diagonal of the seed is

$$\delta(s) = t_s - p_s.$$

For an exact ungapped match, this is equivalently $\delta(s) = t_e - p_e$. Consequently, two seeds can belong to the same extended match only if they have the same pattern identifier and diagonal.

To retrieve such seeds efficiently, FastSD maintains the active chain endpoints in a tagged deque. Each node in the deque stores

$$\bigl(\mathrm{pred}(c),\, S(c),\, \mathrm{id}(c)\bigr),$$

where $\mathrm{pred}(c)$ is the identifier of the preceding chain record, $S(c)$ is the current chain score, and $\mathrm{id}(c)$ is the identifier used to access the complete chain record. The node is assigned two tags: the diagonal of the terminal seed, $\delta(c)$, and its pattern identifier, $m(c)$. The full chain is stored separately, so the deque contains only the information required to identify and update an extension candidate. The deque is implemented as a doubly linked list. Its head and tail pointers provide constant-time insertion and removal at either end, while the use of individually allocated nodes keeps node addresses stable until removal. In addition to the primary linked list, three hash tables index the nodes:

$$\begin{aligned}
H_{\delta}[\delta] &\to \text{nodes having diagonal } \delta, \\
H_{m}[m] &\to \text{nodes associated with pattern } m, \\
H_{\delta,m}[(\delta, m)] &\to \text{nodes having both tags } (\delta, m).
\end{aligned}$$

Each hash-table entry contains a linked list of pointers to nodes in the primary deque. These lists do not duplicate the stored chain information.

Every node also stores an iterator to its position in each of its three index lists. Therefore, once a node has been identified, it can be removed directly from the primary deque and all three indexes without searching any of the lists. This property is required by the extend case, which may replace a node located in the middle of the deque. Seeds are processed in increasing target-coordinate order. A newly created chain endpoint is appended to the back of the deque. Because target positions are processed monotonically, the deque is ordered by the target end coordinate of each chain's terminal seed. At target position $x$, nodes are removed from the front while

$$t_e(c) < x.$$

Before removal, the corresponding chain is transferred to the structures used for general local-chaining queries. Thus, the tagged deque contains the chain endpoints that remain eligible for extension at the current sweep position. Suppose a new seed begins at target coordinate $x$, pattern coordinate $y$, and belongs to pattern $m$. Its lookup key is

$$(\delta, m) = (x - y, m).$$

FastSD obtains the extension candidates directly from

$$H_{\delta,m}[(x - y, m)].$$

This query excludes chains from other patterns and chains lying on different alignment diagonals without examining them individually. The retrieved candidates are additionally checked against the configured extension threshold. For seed length $k$ and threshold $\tau_{\mathrm{ext}}$, the implementation requires

$$x - t_e(c) < k\tau_{\mathrm{ext}}.$$

When a candidate satisfies these conditions, its terminal seed is replaced by a seed that preserves the original target and pattern start coordinates but uses the end coordinates of the new match. If the pattern end changes from $p_e$ to $p'_e$, the score and reconstructed length are increased by the newly covered pattern interval:

$$S'(c) = S(c) + w_M(p'_e - p_e).$$

A node containing the updated chain state is appended to the deque, and the obsolete node is removed through its pointer. Replacing the node also updates its position in the sweep order and ensures that all tag indexes refer to the current terminal seed. Let $A$ be the number of active nodes and let $z_{\delta,m}$ be the number of nodes having a queried diagonal–pattern pair. Under the expected constant-time behavior of the hash tables, insertion, removal by pointer, and removal from either end require expected $O(1)$ time. Locating the combined-tag bucket requires expected $O(1)$ time, while materializing and examining its candidates requires $O(z_{\delta,m})$ time and temporary space. This replaces an $O(A)$ scan of all active chains. Each node is inserted and removed at most once for a given chain state, so front-of-deque expiration has $O(1)$ amortized cost per node. The primary deque and its three indexes use $O(A)$ total space, although each node incurs constant additional storage for three index-list references and their corresponding iterators.

### S3 Tree of 200 monomer set

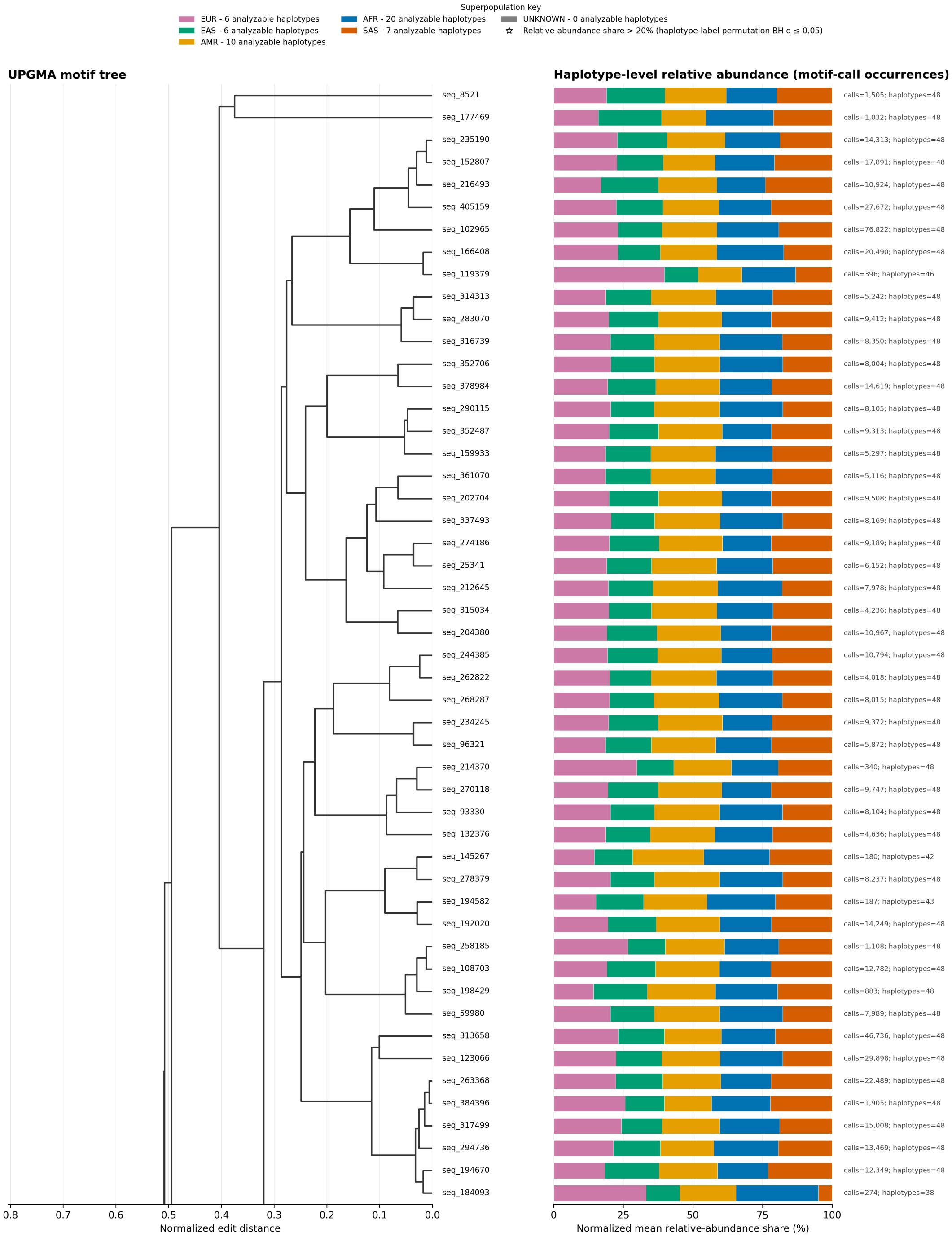

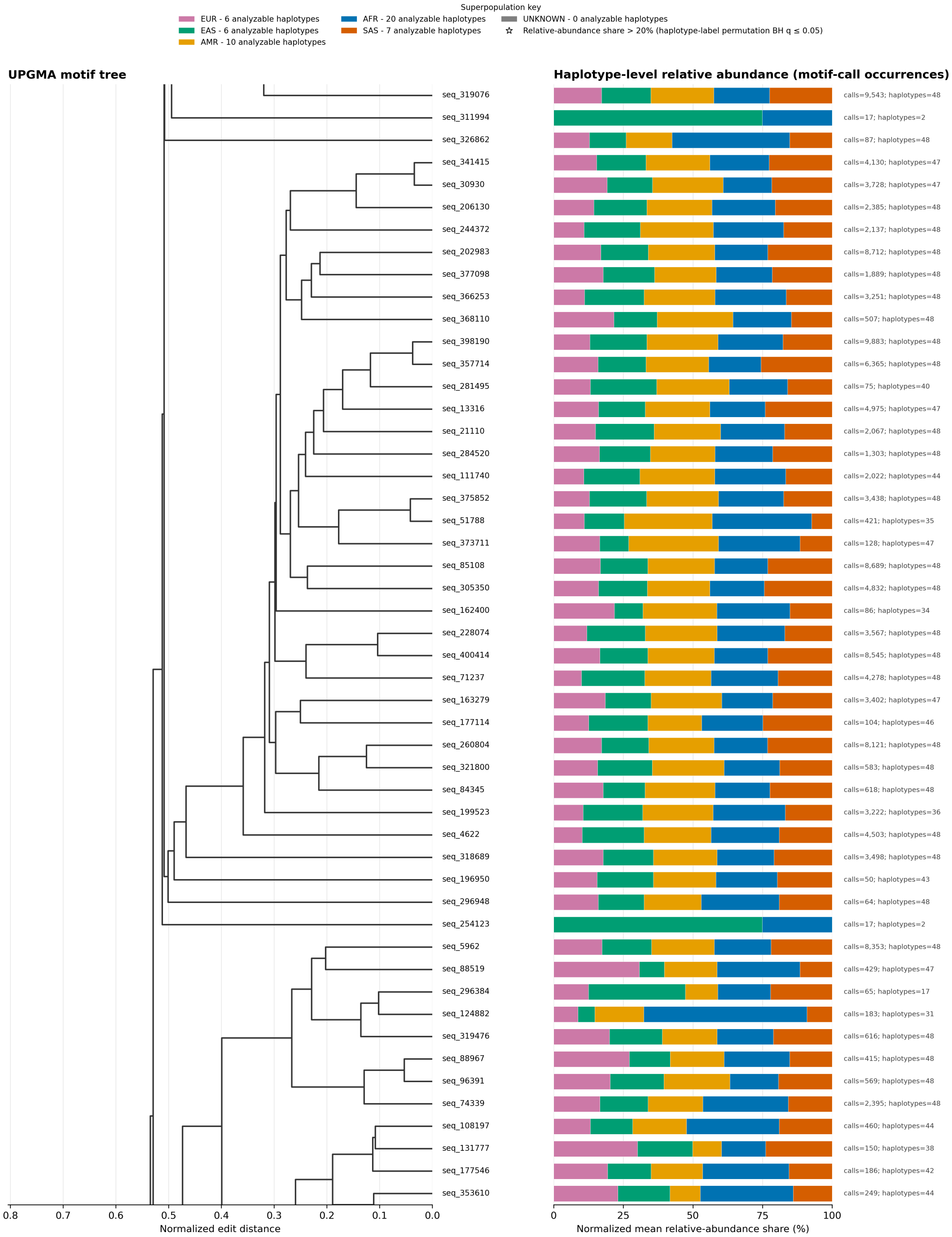

Superpopulation key
EUR - 6 analyzable haplotypes
EAS - 6 analyzable haplotypes
AMR - 10 analyzable haplotypes
AFR - 20 analyzable haplotypes
SAS - 7 analyzable haplotypes
UNKNOWN - 0 analyzable haplotypes
☆ Relative-abundance share > 20% (haplotype-label permutation BH q ≤ 0.05)
UPGMA motif tree
Haplotype-level relative abundance (motif-call occurrences)
seq_319076 calls=9,543; haplotypes=48
seq_311994 calls=17; haplotypes=2
seq_326862 calls=87; haplotypes=48
seq_341415 calls=4,130; haplotypes=47
seq_30930 calls=3,728; haplotypes=47
seq_206130 calls=2,385; haplotypes=48
seq_244372 calls=2,137; haplotypes=48
seq_202983 calls=8,712; haplotypes=48
seq_377098 calls=1,889; haplotypes=48
seq_366253 calls=3,251; haplotypes=48
seq_368110 calls=507; haplotypes=48
seq_398190 calls=9,883; haplotypes=48
seq_357714 calls=6,365; haplotypes=48
seq_281495 calls=75; haplotypes=40
seq_13316 calls=4,975; haplotypes=47
seq_21110 calls=2,067; haplotypes=48
seq_284520 calls=1,303; haplotypes=48
seq_111740 calls=2,022; haplotypes=44
seq_375852 calls=3,438; haplotypes=48
seq_51788 calls=421; haplotypes=35
seq_373711 calls=128; haplotypes=47
seq_85108 calls=8,689; haplotypes=48
seq_305350 calls=4,832; haplotypes=48
seq_162400 calls=86; haplotypes=34
seq_228074 calls=3,567; haplotypes=48
seq_400414 calls=8,545; haplotypes=48
seq_71237 calls=4,278; haplotypes=48
seq_163279 calls=3,402; haplotypes=47
seq_177114 calls=104; haplotypes=46
seq_260804 calls=8,121; haplotypes=48
seq_321800 calls=583; haplotypes=48
seq_84345 calls=618; haplotypes=48
seq_199523 calls=3,222; haplotypes=36
seq_4622 calls=4,503; haplotypes=48
seq_318689 calls=3,498; haplotypes=48
seq_196950 calls=50; haplotypes=43
seq_296948 calls=64; haplotypes=48
seq_254123 calls=17; haplotypes=2
seq_5962 calls=8,353; haplotypes=48
seq_88519 calls=429; haplotypes=47
seq_296384 calls=65; haplotypes=17
seq_124882 calls=183; haplotypes=31
seq_319476 calls=616; haplotypes=48
seq_88967 calls=415; haplotypes=48
seq_96391 calls=569; haplotypes=48
seq_74339 calls=2,395; haplotypes=48
seq_108197 calls=460; haplotypes=44
seq_131777 calls=150; haplotypes=38
seq_177546 calls=186; haplotypes=42
seq_353610 calls=249; haplotypes=44
0.8 0.7 0.6 0.5 0.4 0.3 0.2 0.1 0.0
Normalized edit distance
0 25 50 75 100
Normalized mean relative-abundance share (%)

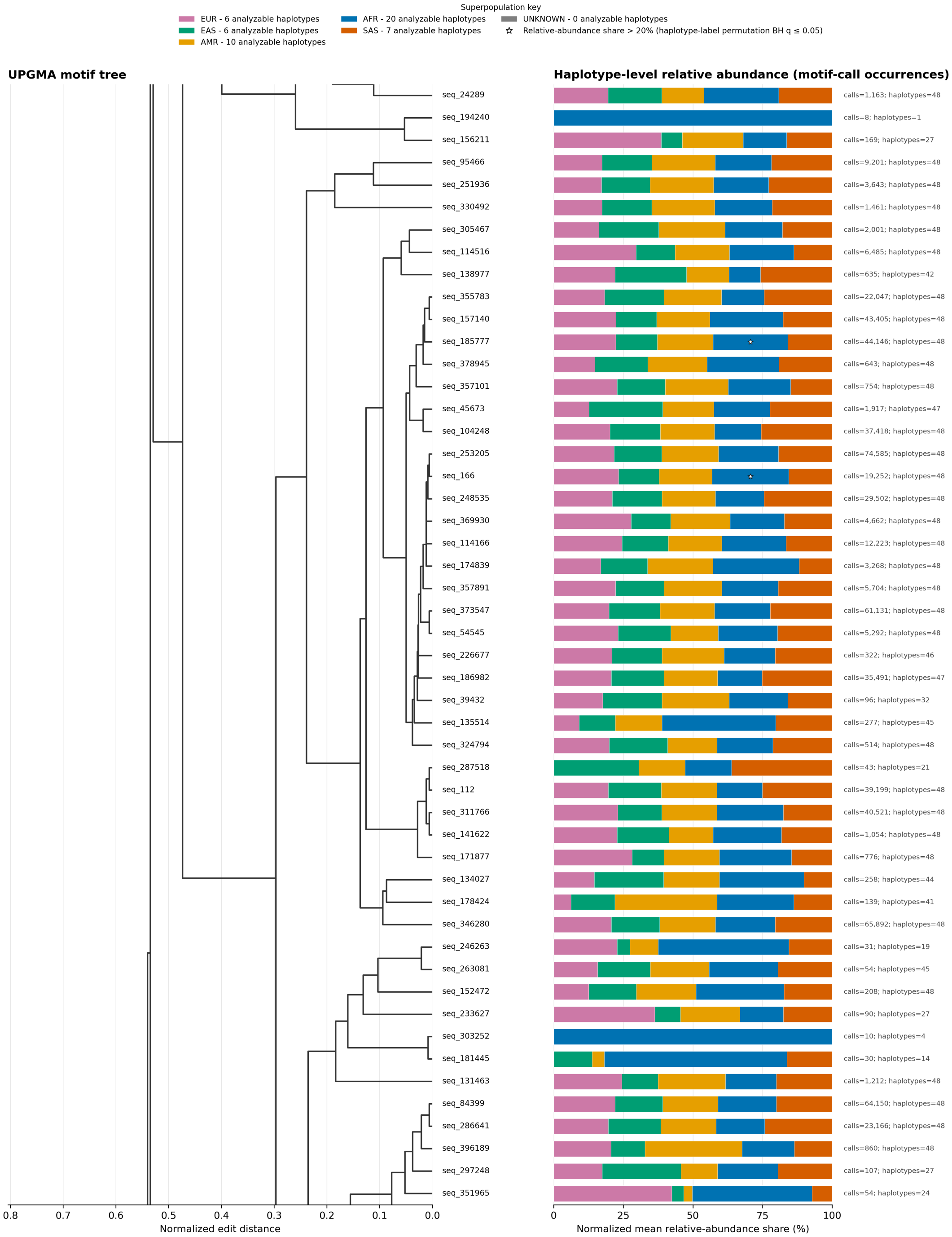

Superpopulation key
EUR - 6 analyzable haplotypes
EAS - 6 analyzable haplotypes
AMR - 10 analyzable haplotypes
AFR - 20 analyzable haplotypes
SAS - 7 analyzable haplotypes
UNKNOWN - 0 analyzable haplotypes
☆ Relative-abundance share > 20% (haplotype-label permutation BH q ≤ 0.05)
UPGMA motif tree
Haplotype-level relative abundance (motif-call occurrences)
seq_24289 calls=1,163; haplotypes=48
seq_194240 calls=8; haplotypes=1
seq_156211 calls=169; haplotypes=27
seq_95466 calls=9,201; haplotypes=48
seq_251936 calls=3,643; haplotypes=48
seq_330492 calls=1,461; haplotypes=48
seq_305467 calls=2,001; haplotypes=48
seq_114516 calls=6,485; haplotypes=48
seq_138977 calls=635; haplotypes=42
seq_355783 calls=22,047; haplotypes=48
seq_157140 calls=43,405; haplotypes=48
seq_185777 calls=44,146; haplotypes=48
seq_378945 calls=643; haplotypes=48
seq_357101 calls=754; haplotypes=48
seq_45673 calls=1,917; haplotypes=47
seq_104248 calls=37,418; haplotypes=48
seq_253205 calls=74,585; haplotypes=48
seq_166 calls=19,252; haplotypes=48
seq_248535 calls=29,502; haplotypes=48
seq_369930 calls=4,662; haplotypes=48
seq_114166 calls=12,223; haplotypes=48
seq_174839 calls=3,268; haplotypes=48
seq_357891 calls=5,704; haplotypes=48
seq_373547 calls=61,131; haplotypes=48
seq_54545 calls=5,292; haplotypes=48
seq_226677 calls=322; haplotypes=46
seq_186982 calls=35,491; haplotypes=47
seq_39432 calls=96; haplotypes=32
seq_135514 calls=277; haplotypes=45
seq_324794 calls=514; haplotypes=48
seq_287518 calls=43; haplotypes=21
seq_112 calls=39,199; haplotypes=48
seq_311766 calls=40,521; haplotypes=48
seq_141622 calls=1,054; haplotypes=48
seq_171877 calls=776; haplotypes=48
seq_134027 calls=258; haplotypes=44
seq_178424 calls=139; haplotypes=41
seq_346280 calls=65,892; haplotypes=48
seq_246263 calls=31; haplotypes=19
seq_263081 calls=54; haplotypes=45
seq_152472 calls=208; haplotypes=48
seq_233627 calls=90; haplotypes=27
seq_303252 calls=10; haplotypes=4
seq_181445 calls=30; haplotypes=14
seq_131463 calls=1,212; haplotypes=48
seq_84399 calls=64,150; haplotypes=48
seq_286641 calls=23,166; haplotypes=48
seq_396189 calls=860; haplotypes=48
seq_297248 calls=107; haplotypes=27
seq_351965 calls=54; haplotypes=24
0.8 0.7 0.6 0.5 0.4 0.3 0.2 0.1 0.0
Normalized edit distance
0 25 50 75 100
Normalized mean relative-abundance share (%)

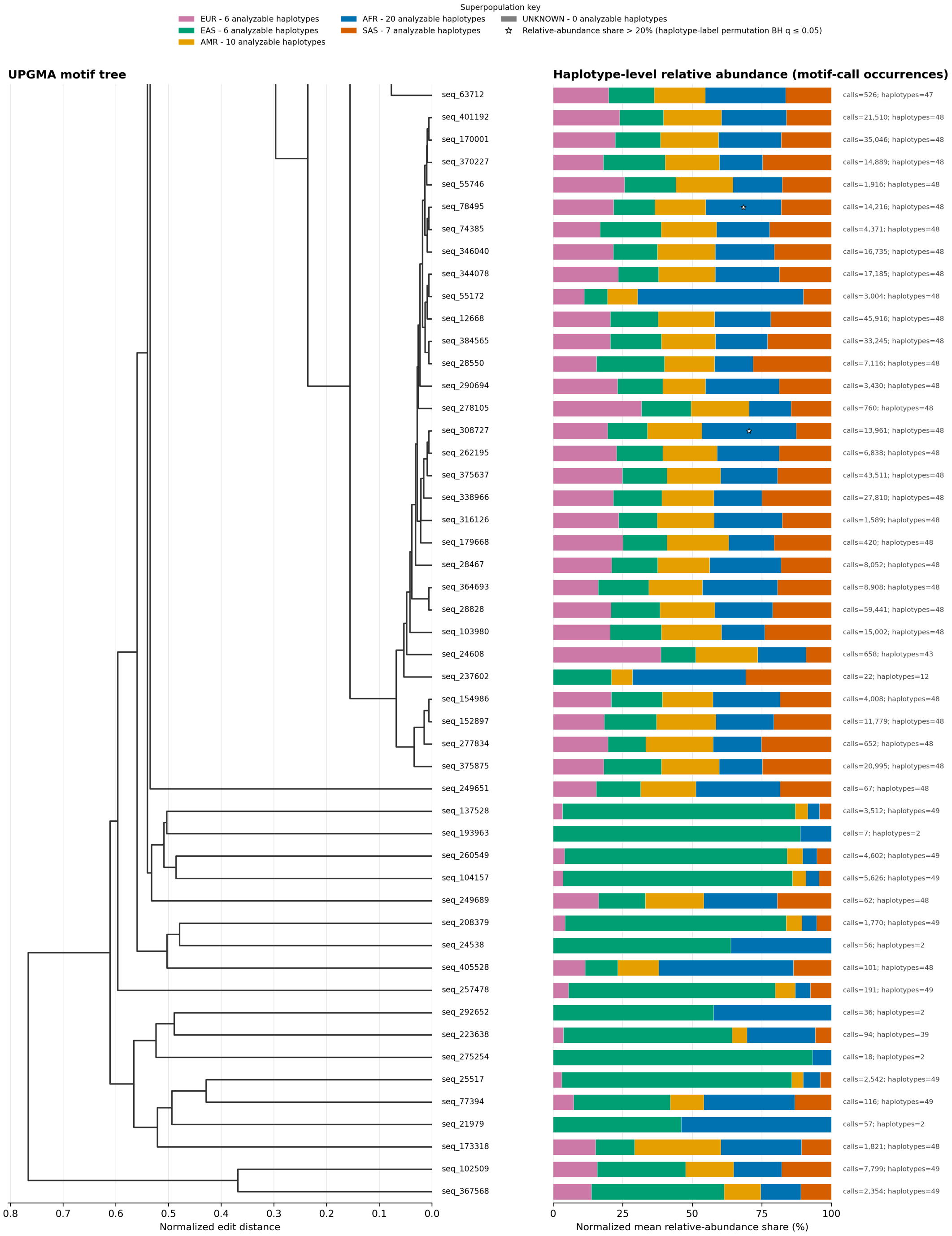


Figure S1: Tree constructed using UPGMA over 200 monomer database clustered down from StringDecomposer annotations. The relative abundance share represented on the right side is colored by continental population.

### S4 Distribution of MAPQ of Pseudo-reads

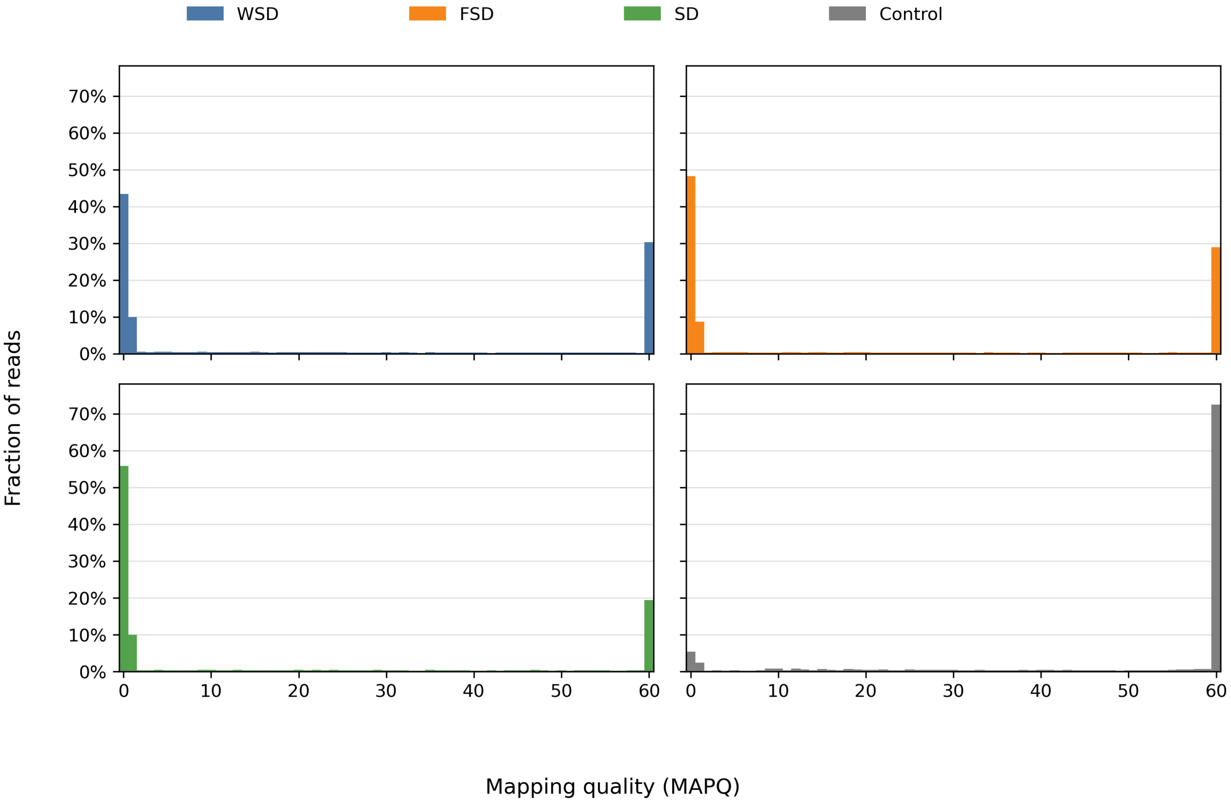


Figure S2: Mapping quality distributions for 5kb pseudo-reads taken from control and reconstructions based off 200 monomers.

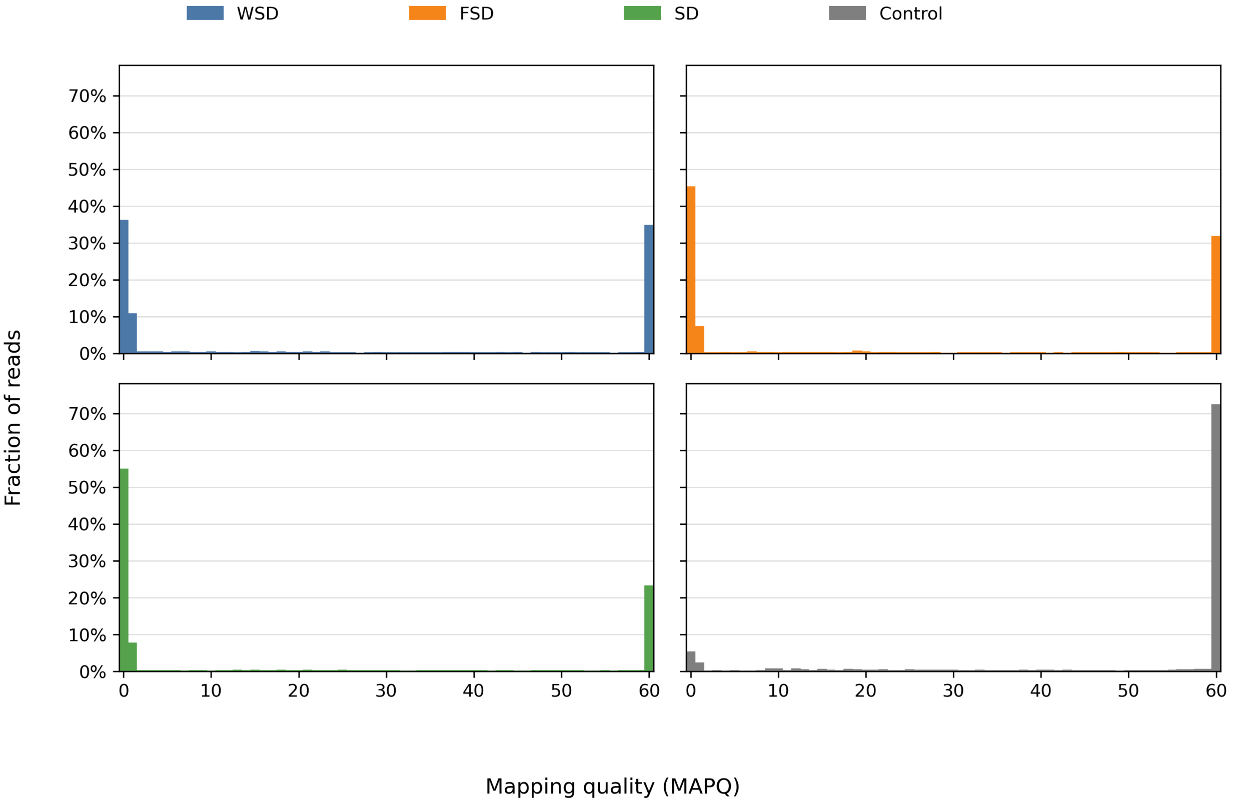


Figure S3: Mapping quality distributions for 5kb pseudo-reads taken from control and reconstructions based off 500 monomers.

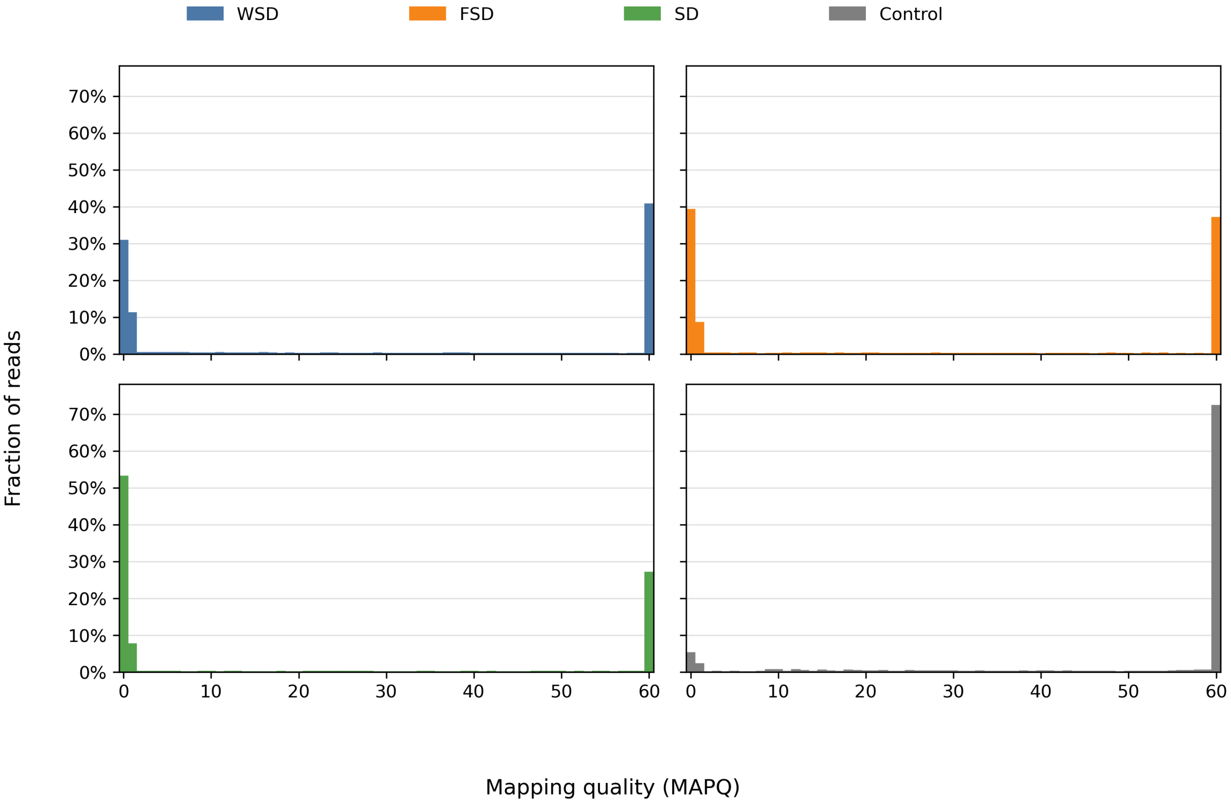


Figure S4: Mapping quality distributions for 5kb pseudo-reads taken from control and reconstructions based off 1,000 monomers.

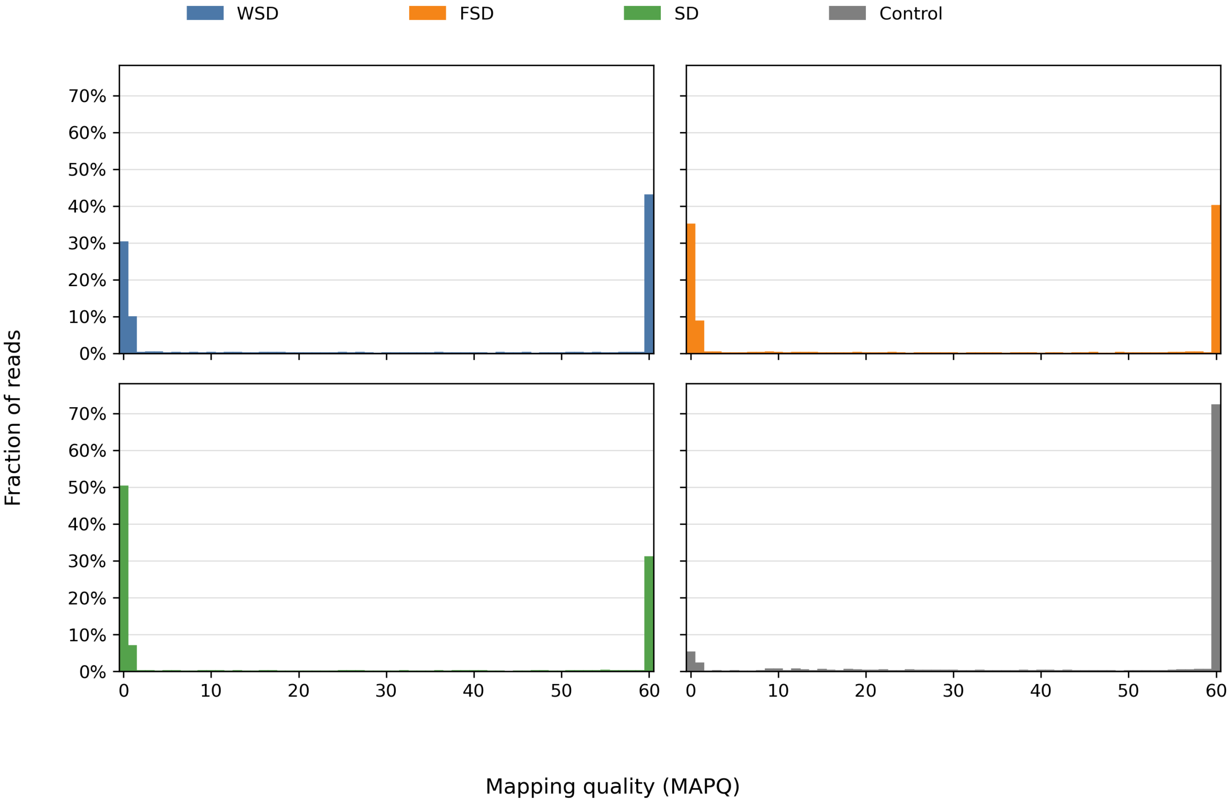


Figure S5: Mapping quality distributions for 5kb pseudo-reads taken from control and reconstructions based off 2,000 monomers.

### S5 FastSD Partial Mode Benchmark

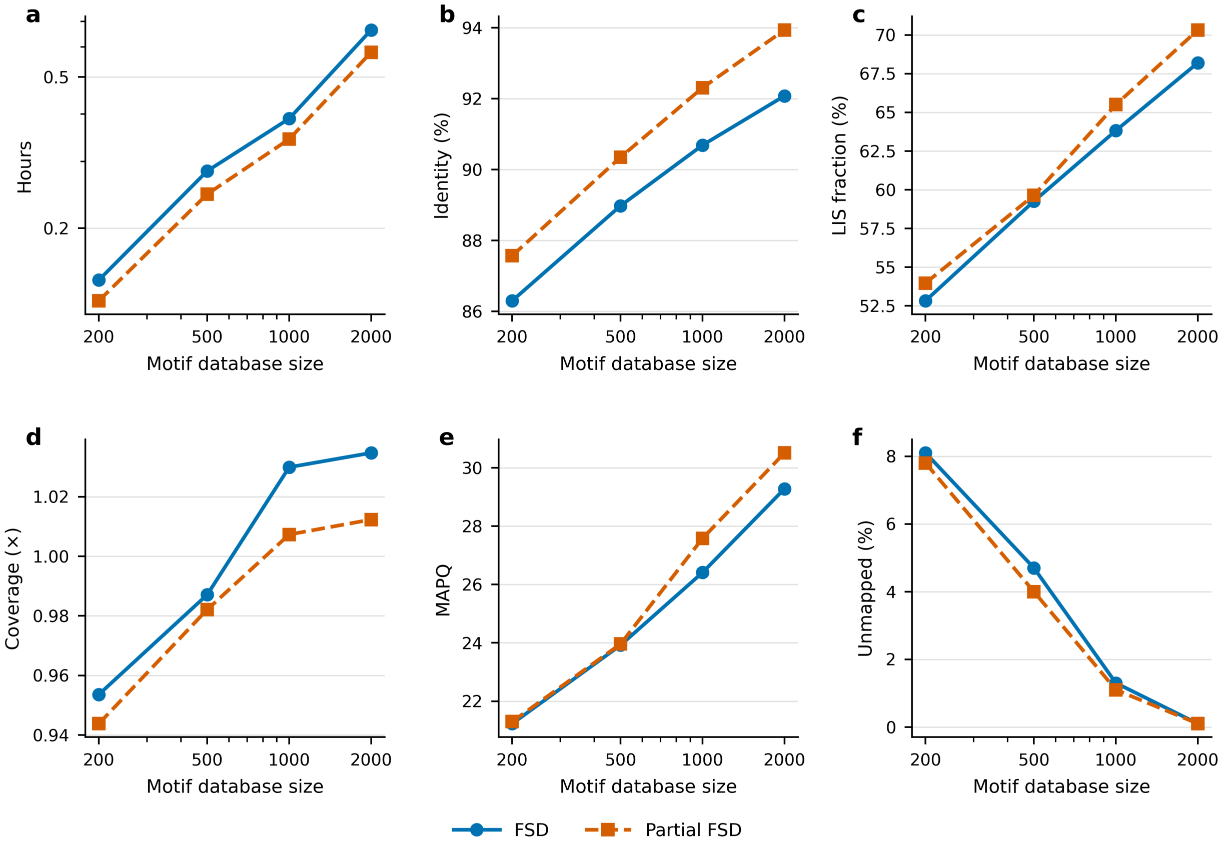


Figure S6: Benchmarking of FastSD with truncated monomers allowed against FastSD without truncated monomers allowed. **a**, Runtime of execution for wall-clock time of single-threaded decomposition. **b**, Mean percent identity of aligned pseudo-reads. **c**, Longest increasing subsequence as a fraction of total mapped pseudo-reads. **d**, Mean coverage of mapped pseudo-reads. Values above 1 reflect overlapping pseudo-reads from insertions in reconstructed sequence. **e**, Mean mapping quality of pseudo-reads. **f**, Fraction of unmapped pseudo-reads.
